# Beyond conventional endpoints: sex differences and individual behavioral profiles in zebrafish (*Danio rerio*) responses to novelty

**DOI:** 10.64898/2026.12.02.770645

**Authors:** Barbara D. Fontana, Camilla W. Pretzel, Kimberly Fontoura, João V. Borba, Cássio M. Resmim, Matthew O. Parker, Denis B. Rosemberg

## Abstract

Sex is increasingly recognized as an important source of behavioral variation, yet its influence is typically evaluated using a limited set of conventional endpoints. Here, we combined machine-learning-based behavioral state classification with conventional behavioral analysis to investigate sex-dependent responses to novelty in the novel tank test (NTT) in adult zebrafish. Adult female and male zebrafish were characterized using locomotor and spatial measures together with four machine-learning-derived behavioral states: Baseline Exploration, Hyperactive State, Thrashing, and Immobility. Behavior during the NTT was organized into distinct and recurring behavioral states with characteristic locomotor signatures. Females exhibited reduced vertical exploration and increased immobility relative to males, whereas total distance traveled did not differ significantly between sexes after correction for multiple comparisons. Both sexes habituated to novelty over time, and within-sex comparisons showed progressive increases in active behavioral states in males and in vertical exploration in females, although no Sex × Time interaction was detected. Exploratory clustering identified four behavioral profiles, and females were overrepresented in a passive, bottom-oriented profile characterized by elevated immobility and reduced exploration. Three profiles that did not differ significantly in vertical exploration differed markedly in behavioral-state composition, suggesting that comparable aggregate outcomes may arise through different behavioral organizations. Together, these findings show that sex-dependent variation in zebrafish behavior in the NTT is visible in behavioral-state occupancy and in the distribution of individual behavioral profiles, in addition to conventional anxiety-like measures. State-resolved analysis may therefore help distinguish behavioral organizations that aggregate endpoints do not separate.

## Introduction

Individuals can reach the same apparent behavioral endpoint through different sequences, state transitions and response strategies, reflecting distinct organizations of behavior (Coppens et al., 2010; Koolhaas et al., 1999). Conventional analyses often reduce this complexity to a small set of aggregate measures, obscuring mechanistically distinct behavioral strategies (Berman et al., 2014; Datta et al., 2019; Wiltschko et al., 2020). Resolving the temporal organization of behavior may recover this hidden structure and reveal variation across biologically meaningful axes. One such axis is biological sex. Understanding how sex shapes the organization of behavior is increasingly important because many neuropsychiatric and neurodevelopmental disorders exhibit pronounced sex differences in prevalence, symptom expression, and underlying neurobiology (Bale and Epperson, 2015; Ngun et al., 2011). Differences between sexes have been documented across numerous species and behavioral domains. For example, evidence from both individual laboratory studies (dos Santos et al., 2021; Fontana et al., 2020; Genario et al., 2020) and recent large-scale international investigations (Hillman et al., 2025) suggests that female zebrafish often display higher anxiety-like behavior than males. However, despite growing recognition of its influence on neurobehavioral outcomes, sex remains insufficiently considered in behavioral research and is frequently unreported. In zebrafish, for example, test batteries incorporating the Novel Tank Test (NTT) found that approximately one-third of studies failed to clearly report the sex of the animals used (Fontana et al., 2026b). This persistent omission may contribute to the under recognition of sex-dependent behavioral variation and obscure biologically meaningful differences between males and females.

The NTT exploits the innate tendency of zebrafish to initially remain near the bottom of a novel environment before progressively exploring upper regions of the tank as perceived risk decreases (Blaser and Rosemberg, 2012; Egan et al., 2009; Levin et al., 2007). As the most widely used behavioral assay for measuring anxiety-like behavior in adult zebrafish (Kalueff et al., 2026), the NTT performance is traditionally quantified using a limited set of measures, including vertical exploration, locomotor activity and immobility. While these endpoints have proven valuable for detecting broad behavioral effects, they capture only a fraction of the rich behavioral repertoire expressed during exploration. Recent advances in automated tracking, pose-estimation tools such as DeepLabCut (Mathis et al., 2018), and supervised machine learning approaches now enable the objective classification of behavioral phenotypes that have historically relied on manual observation and scoring (Fontana et al., 2026a, 2025a; Mamede et al., 2024; Marques et al., 2018). Yet a more fundamental question is how behavior is organized to produce a response to novelty, and whether sex shapes that organization. Behavioral responses to novelty unfold as dynamic changes in movement organization, posture, and behavioral state expression, such that individuals may reach similar outcomes through different underlying strategies. Conventional endpoints, which involve aggregating over this structure, cannot distinguish such strategies, but resolving behavior into its constituent states and their temporal organization can.

Thus, in the present study we asked how sex influences the organization of behavioral responses to novelty in adult zebrafish, and whether males and females can reach comparable anxiety-like outcomes through distinct behavioral strategies. To address this, we combined traditional NTT endpoints with machine-learning-derived behavioral states, which were integrated with locomotor measures to generate individual behavioral profiles. We then examined whether responses to novelty are organized into distinct individual behavioral profiles and whether these profiles are differentially represented between sexes. By combining state-based, temporal, and individual-level analyses, we aim to determine whether males and females differ in overall anxiety-like behavior and whether these differences are further reflected in the organization of behavior, habituation dynamics across the test, and the expression of distinct behavioral phenotypes.

## Material and Methods

### Animal Husbandry and Experimental Design

Adult zebrafish (*n* = 80; 40 females and 40 males; 4–6 months old) were obtained from a local supplier (Hobby Aquários, RS, Brazil). Sample size was determined a priori assuming a large effect size (Cohen’s d = 0.9), α = 0.05, and statistical power of approximately 0.80 for detecting sex-dependent differences using a two-tailed independent-samples t-test which resulted in a sample size of 21 animals per group. Fish of the short-fin phenotype were maintained under constant filtration and aeration in 40-L tanks filled with non-chlorinated water (2 fish/L). Water temperature was maintained at 27 ± 1 °C, pH 7.0–7.2, dissolved oxygen at 6.0 ± 0.1 mg/L, and total ammonia < 0.01 mg/L. Animals were acclimated to laboratory conditions for at least 14 days prior to experimentation and fed three times daily with commercial granulated food (Daily Gran, OceanTech, Brazil). Fluorescent lamps provided a 14:10 h light/dark photoperiod (lights on at 07:00). Behavioral testing was conducted between 09:00 and 16:00, and tank water was renewed between subjects to avoid increased subject variability and increased cortisol levels (Fontana et al., 2021).

To investigate sex-dependent behavioral responses in the NTT, fish were individually tested in six independent experimental batches. To achieve a sufficiently large sample size for population-level analyses, data from control animals collected across multiple experiments conducted over approximately one year were combined. Only animals that had not undergone any experimental manipulation prior to testing were included, thus, all fish were transferred directly from their home tanks to the NTT. Within each batch, females and males were housed together in mixed-sex home tanks, and testing order was randomized to minimize potential batch effects. All behavioral sessions were video recorded for subsequent offline analysis. Animals were tested in six batches (*n* = 4–40 analyzed animals per batch), each of which contained both females and males. Importantly, the sex ratio did not differ between batches (Fisher’s exact test, *p* = 0.97). To assess whether pooling across batches influenced the main results, sex comparisons were repeated with batch included as a covariate (linear models, Type II sums of squares) and within the largest batch alone (*n* = 40; 20 females and 20 males) (**Table S1**). Following behavioral testing, animals were anesthetized using rapid cooling (2–4 °C) and euthanized by decapitation. Sex was initially determined based on external morphological characteristics and subsequently confirmed by post-mortem gonadal inspection (Westerfield, 2000). All experiments were approved by the Institutional Animal Use Ethics Committee (CEUA/UFSM, protocol number 412110722), in compliance with National Institutes of Health Guide for the Care and Use of Laboratory Animals.

### Novel Tank Diving Test (NTT)

The NTT assesses anxiety-like and defensive behavior by exploiting the innate tendency of zebrafish to initially remain near the bottom of a novel tank before progressively exploring upper regions (Blaser and Rosemberg, 2012; Egan et al., 2009; Levin et al., 2007). Fish were individually placed in the experimental tank (25 cm length × 15 cm height × 5 cm width; 10 cm water column depth) and recorded for 5 min using a Logitech C920 Pro HD camera (1920 × 1080 pixels, 30 frames/s). Animal posture and movement were quantified using DeepLabCut (Mathis et al., 2018). A markerless pose-estimation network was trained using 540 manually annotated frames to track the X and Y coordinates of the head, trunk, and tail. Model performance was evaluated on an independent test set, yielding a root mean square error (RMSE) of 2.56 pixels. Coordinates were smoothed with a Savitzky–Golay filter (third-order polynomial, 5-frame window) and converted to metric units (38 pixels/cm). Frame-to-frame steps implying speeds above 0.20 m/s were treated as tracking errors and excluded, steps shorter than 1 mm were set to zero, and only the first 300 s (9,000 frames) of each recording were analyzed. The tank bottom was estimated as the 1st percentile of head height across the trial, the 10-cm water column above it was divided into three equal zones (bottom, middle and top), and distance from the bottom was the mean vertical distance of the head above this reference. The tracked coordinates were used to extract both conventional locomotor measures and a range of postural and kinematic features describing body orientation, movement dynamics, and behavioral organization. Classical behavioral endpoints included total distance traveled (cm), mean speed (cm/s), max speed (cm/s), time spent in the bottom, middle and top zone (s), number of entries into the bottom and middle zones, and distance from the bottom (cm), all calculated from head position tracking. Distance traveled excluded frames classified as immobile, mean speed was total distance divided by elapsed time, and maximum speed was the peak of a 0.8-s moving average of instantaneous speed.

To facilitate interpretation of the machine-learning-derived behavioral states and identify the locomotor features most strongly associated with state occupancy and transitions, we additionally quantified a set of higher-order kinematic metrics describing path geometry, turning behavior, high-speed swimming, and immobility. Thus, absolute turn angle (°) quantified the cumulative heading change of the animal within each time bin, calculated by summing the unsigned frame-to-frame change in heading (the trunk-to-head direction), ignoring frames with a displacement of 2 mm or less. Because this measure aggregates over all detected movement, it is intrinsically coupled to locomotor activity: animals that travel further acquire greater turning angle simply by having more frames in which a turn can occur. Considering this, meander (°/m) was calculated as absolute turn angle normalized to distance traveled, yielding a measure of path curvature independent of overall activity level. Tortuosity was computed within a centered ∼1-second sliding window as the ratio of cumulative path length to net (straight-line) displacement between the window’s first and last positions. Values approaching 1 indicate linear, directed movement, whereas elevated values reflect path doubling-back, zigzagging, or directionless darting. Tortuosity time was the total duration of periods in which tortuosity exceeded 2 for at least 0.5 s (windows with a net displacement below 5 mm were not scored). Fast-swimming time was defined as the total duration of periods in which instantaneous swimming speed exceeded 0.06 m/s (6 cm/s) for a minimum sustained duration of 0.5 s, capturing discrete bouts of rapid, startle-like locomotion kinematically distinct from baseline cruising speed. Finally, calculated immobility reflects periods in which the standard deviation of horizontal head position within a centered 1-s window fell below 1 mm, sustained for at least 2.0 s. Camera position, distance, and lighting conditions were maintained constant across all testing sessions to ensure consistency in behavioral tracking and analysis.

### Supervised Machine Learning Training and Validation

Behavioral classification models were developed in R (version 4.5.0). Features were extracted from DeepLabCut-derived body coordinates and included postural, kinematic, locomotor, and spatial descriptors of behavior. These features were calculated using multiple sliding temporal windows of varying duration, allowing the quantification of both rapid behavioral events and longer-lasting movement patterns (centered windows of 7 to 31 frames, approximately 0.2 to 1 s). Extracted variables included body angles, angular velocity and acceleration, inter-point distances, projected movement relative to body orientation, centroid-based locomotor metrics, tail oscillation measures, turning dynamics, and spatial occupancy features. Velocity components labelled X and Y (**Fig. S1B**) refer to the frame-to-frame displacement of each body point projected onto the fish’s own body axis (X, along the trunk-to-head direction; Y, perpendicular to it), and pose-derived distances (*e.g.*, head–trunk and tail–head distances) were not normalized to body length. Four behavioral states (Baseline Exploration - BE; Hyperactive State - HS; Thrashing - TR; and Immobility - IM) were manually annotated and used as ground truth labels for supervised machine learning. BE corresponded to standard exploratory swimming, IM to the absence of movement, HS to burst-like hyperlocomotion with erratic and zig-zag trajectories included, and TR to a sustained escape-like behavior characterized by repeated bottom-directed swimming and/or prolonged inclined body posture near the tank wall (**Video S1**). Behavioral annotations were performed independently by two expert researchers, and only clearly identifiable behavioral episodes were assigned labels, thereby minimizing classification ambiguity and label noise. Annotations were obtained from 20 fish (11 females and 9 males) recorded under the same conditions, none of these animals were used for data analysis. Of the 26,140 overlapping annotations, 22,994 frames received concordant labels from both annotators and were retained as ground-truth data (inter-rater agreement = 87.96%; Cohen’s κ = 0.853). The final training dataset exhibited a relatively balanced class distribution, with all behavioral states represented by at least 17% of the annotated training frames.

Four classification algorithms were evaluated, including Random Forest (RF), Extreme Gradient Boosting (XGBoost), k-Nearest Neighbors (k-NN), and Multi-Layer Perceptron (MLP). Models were trained using a random 80:20 frame-level training–testing split stratified by behavioral class and optimized by grid-search hyperparameter tuning with 10-fold cross-validation on the training set (features centered and scaled) to reduce overfitting and estimate classification performance. The dataset was generated using a sliding-window approach, resulting in temporally adjacent and partially correlated samples across training and testing sets. Classification performance was assessed using confusion matrices and multiple evaluation metrics, including sensitivity, specificity, F1-score, Matthews Correlation Coefficient (MCC), and area under the receiver operating characteristic curve (AUC), with MCC and AUC computed for each class versus all others (**Table S2**). Among the evaluated models, XGBoost achieved the best overall performance across all behavioral classes, with an overall test accuracy of 99.1% and a Cohen’s κ of 0.988, indicating high agreement with the testing set. The optimized XGBoost model (nrounds = 800, max_depth = 8, eta = 0.1, gamma = 0, min_child_weight = 1, colsample_bytree = 0.8, subsample = 0.8) was subsequently used for automated behavioral classification of the experimental dataset. Predicted labels were smoothed with a 15-frame (0.5 s) centered rolling mode and restricted to the first 300 s of each recording. Consecutive frames with the same label were merged into bouts, and each change from one bout to a different state was counted as a transition (self-transitions were therefore excluded). Counts were pooled across animals, and transition probabilities were expressed as the proportion of transitions from each source state to each destination state. Overall classification performance and feature importance for the XGBoost algorithm are presented in **Fig. S1**. The method used for training and validating the machine learning models was based on previous studies (Fontana et al., 2026a, 2025a).

To evaluate the classifier under conditions closer to routine use, the XGBoost model was additionally applied to continuous 60-s segments (1,800 frames each) from four fish that were not used for model training or tuning (2 males and 2 females). Unlike the training annotations, which included only clearly identifiable episodes, every frame of these segments was annotated, including ambiguous and transitional frames, independently by two experienced raters. Two fish were annotated during the first minute of the test (0 – 60 s) and two during the fifth minute (240 – 300 s). Model predictions (smoothed labels) were compared frame by frame with each rater and with the consensus label, defined as frames in which both raters assigned the same state. Agreement was expressed as the percentage of frames with the same label and as Cohen’s κ, pooled across fish and as mean ± SD across fish, and class-specific recall and precision were calculated relative to the consensus label.

### Behavioral clustering and phenotyping: Unsupervised Model

Individual behavioral profiles were identified using an unsupervised machine-learning approach, which groups animals by similarity in their behavior without reference to any predefined labels (independently of sex). Each animal was summarized by six features from the 5-min trial: total distance traveled, mean distance from the tank bottom, and time spent in each of four predefined states (IM, BE, TR and HS) derived from a supervised behavioral classifier. No values were missing for these features, which were z-scaled to ensure equal contribution. Animals were then clustered by community detection: each was linked to its k most similar peers (similarity = 1/(1 + *Euclidean* distance)) to form a k-nearest-neighbor graph, which the Louvain algorithm partitioned into communities of densely interconnected animals. The neighborhood size k (tested 3–15) was evaluated with three internal validation indices (Calinski-Harabasz, silhouette, Davies-Bouldin), and k = 9 was used because it lay within the range of k values with the highest combined rank (k = 7–11) and yielded four profiles that were stable under bootstrap resampling (**Fig. S2**), and clusters smaller than 15% of the sample were merged into the nearest centroid. Reproducibility was quantified by bootstrap Jaccard stability (200 subsamples at 80%; > 0.75 = stable) (Hennig, 2007), and the phenotype space was visualized using an unsupervised projection (UMAP). In each bootstrap subsample, graph construction, Louvain partitioning and small-cluster merging were repeated on the scaled features. Sensitivity to the neighborhood size was assessed by repeating the clustering for k = 7–13 (100 random Louvain seeds each) and comparing each solution with the k = 9 solution using the adjusted Rand index (ARI) and the Jaccard overlap of each cluster with its best-matching cluster (**Table S3B**). To evaluate the clusters with variables that were not clustering inputs, maximum speed, fast-swimming time, tortuosity time, absolute turn angle and meander were compared across clusters using one-way ANOVA with FDR correction and Tukey’s test (**Table S3C**). Because the six clustering features were themselves compared across clusters, those comparisons describe the partition and do not independently validate the clusters, which are therefore treated as exploratory behavioral profiles.

### Statistical Analysis

All analyses were performed in R (version 4.5.0). Behavioral metrics from the NTT were compared between female and male zebrafish. Normality and homogeneity of variance were assessed using the Shapiro-Wilk and Levene’s tests, respectively. Sex differences were analyzed using Welch’s two-sample t-tests, with Wilcoxon rank-sum tests performed as a sensitivity analysis. Effect sizes are reported as Cohen’s d (female − male) with 95% confidence intervals. P values were adjusted using the Benjamini–Hochberg false discovery rate (FDR) across the 17 whole-session endpoints; adjusted p values are given in the text unless stated otherwise. Wilcoxon tests led to the same conclusion as the t-tests for every endpoint (**Table S1C**). Two recordings (one female and one male) ended at approximately 242 s instead of 300 s; these animals were excluded from all analyses, giving a final sample of 39 females and 39 males. Time spent in the bottom, middle, and top zones was analyzed using mixed repeated-measures ANOVA, with Sex as a between-subjects factor and Zone as a within-subjects factor, followed by comparisons between sexes within each zone (Holm correction across zones). Time-binned (30-s) behavioral data were analyzed using mixed repeated-measures ANOVA, with Sex as a between-subjects factor and Time as a within-subjects factor. Greenhouse-Geisser corrections were applied when appropriate. Because model residuals deviated from normality for all time-binned variables, post hoc tests were nonparametric and used all animals with data in each bin: when the main effect of Sex or the Sex × Time interaction was significant, sexes were compared at each bin with Wilcoxon rank-sum tests (Holm correction across the 10 bins), and when the main effect of Time was significant, each bin was compared with the first 30-s bin within each sex using Wilcoxon signed-rank tests (Holm correction within sex). Importantly, cluster-by-sex association (sex was not a clustering variable) was tested by Fisher’s exact test, with per-cluster enrichment evaluated by a two-sided permutation test (10,000 label shuffles) and Benjamini-Hochberg FDR correction (significant at p < 0.05). Comparisons of clustering features across clusters were performed using one-way ANOVA followed by Tukey’s test. Data are presented as mean ± SEM, and statistical significance was defined as *p* < 0.05. Pearson correlation analyses were conducted to compare ML states with conventional metrics.

## Results

### Machine-Learning-Derived Behavioral States Exhibit Distinct Behavioral Signatures

Before analyzing the experimental dataset, classifier performance was evaluated on continuous 60-s segments from four fish that were not used for model training, in which every frame was annotated, including transitional frames. Inter-rater agreement on these segments (78.5%, κ = 0.68) was lower than for the clearly identifiable episodes used for training (87.96%, κ = 0.853). The model agreed with each rater to a similar extent as the raters agreed with each other (79.8%, κ = 0.70 and 74.5%, κ = 0.63), and with the consensus label in 85.5% of the 5,653 frames in which both raters agreed (κ = 0.79; 84.7 ± 13.7% across fish; **Fig. S1C**).

Using the best-performing supervised machine-learning classifier, each frame was assigned to one of four behavioral states. BE was the predominant state, accounting for 65% of total recording time, followed by HS (18%), IM (12%), and TR (4%) (**Fig. 1A**). These findings indicate that exploratory behavior represented the dominant behavioral mode during exposure to the novel environment, whereas hyperactive, immobile, and thrashing states occurred less frequently. Analysis of transition probabilities revealed structured behavioral dynamics among the four classified states (**Fig. 1B**). Self-transitions were not defined because consecutive frames of the same state were collapsed into bouts. Most transitions out of HS, TR and IM led into BE. Because BE also occupied most of the recording time, this pattern is expected partly from state occupancy, and we therefore describe BE as the most common transition target rather than as a behavioral hub. Transitions between HS and TR were comparatively less common, while transitions involving IM occurred at lower frequencies overall. These patterns demonstrate that behavioral responses during the NTT were organized into recurring sequences of state transitions rather than isolated behavioral events.

**Fig. 1.**
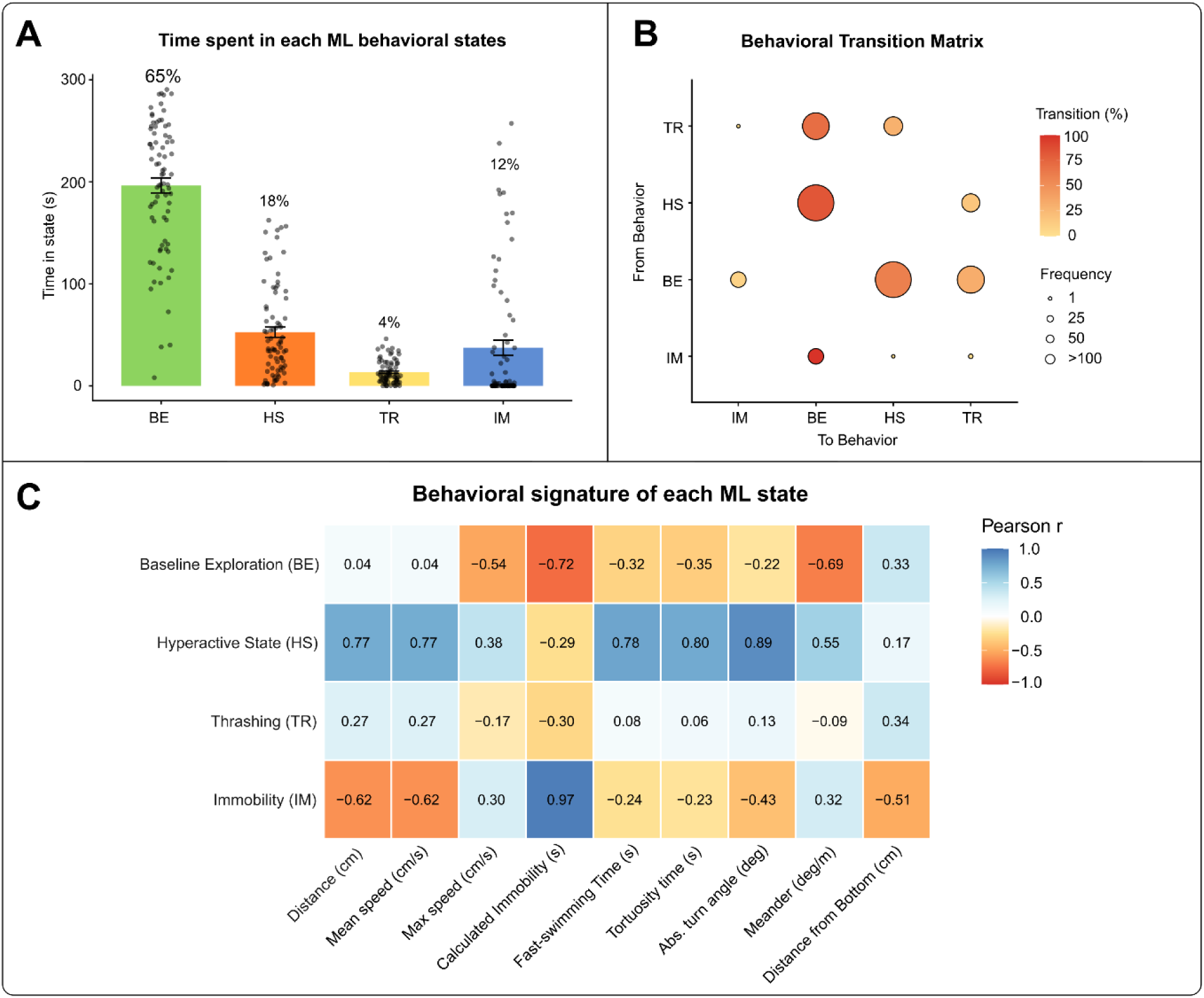
Machine learning-derived behavioral states and transition dynamics in the novel tank test (NTT). **(A)** Time spent in each machine learning (ML)-derived behavioral state across the 5-min novel tank test, including Baseline Exploration (BE), Hyperactive State (HS), Thrashing (TR), and Immobility (IM). Percentages indicate the proportion of total recording time occupied by each state across all animals. Data are presented as mean ± S.E.M., with individual data points shown. **(B)** Behavioral transition matrix showing the frequency and probability of transitions between ML-derived behavioral states. Transitions were counted between consecutive bouts of different states; self-transitions are therefore not shown. Counts are pooled across animals over the first 300 s of each test. Bubble size represents transition frequency and color intensity represents transition probability (%). **(C)** Behavioral signatures of each ML-derived state represented as Pearson correlation coefficients between state occupancy and conventional behavioral endpoints, including distance traveled (cm), mean speed (cm/s), maximum speed (cm/s), calculated immobility (s), fast-swimming time (s), tortuosity time (s), absolute turn angle (deg), meander (deg/m), and distance from the bottom (cm). Positive correlations are shown in blue and negative correlations in red.

To characterize the behavioral features associated with each ML-derived state, state occupancy was correlated with conventional NTT endpoints (**Fig. 1C**). BE was negatively associated with immobility duration (r = −0.72) and meandering (r = −0.69). In contrast, HS exhibited strong positive correlations with locomotor activity measures, including distance traveled (r = 0.77), mean speed (r = 0.77), fast-swimming time (r = 0.78), tortuosity (r = 0.80), absolute turn angle (r = 0.89), and meandering (r = 0.55). IM showed the opposite pattern, displaying strong positive associations with calculated immobility (r = 0.97) and negative correlations with distance traveled (r = −0.62), mean speed (r = −0.62) and distance from the bottom (r = −0.51). TR exhibited a distinct correlation profile characterized only by weak associations with conventional NTT endpoints. Collectively, these results demonstrate that each classified state was associated with a distinct combination of locomotor and spatial behavioral features.

### Sex Differences in Overall Novel Tank Behavioral Profiles

Sex differences were observed in several behavioral measures during the NTT (**Fig. 2**). Distance traveled (t_(76.00)_ = −2.13, p = 0.062) and mean swimming speed (t_(76.00)_ = −2.13, p = 0.062) did not differ between sexes after FDR correction (unadjusted p = 0.036 and 0.036, respectively). Thus, the observed sex-related difference in locomotor activity should be interpreted with caution. In contrast, males maintained a higher mean distance from the bottom of the tank than females (t_(72.32)_ = -3.72, p = 0.004, d = −0.84, 95% CI [-1.31, −0.37]). To further characterize vertical exploration, zone occupancy was analyzed using a repeated-measures ANOVA with Zone as the within-subject factor and Sex as the between-subject factor. A significant main effect of Zone (F_(1.28, 97.15)_ = 225.72, p < 0.001, ges = 0.75) and a significant Sex × Zone interaction (F_(1.28, 97.15)_ = 11.44, p < 0.001, ges = 0.13) were detected, whereas the main effect of Sex was not significant (F_(1,76)_ = 1.00, p = 0.321), as expected because the three zone times sum to the session duration for every animal. Post hoc comparisons revealed that females spent more time in the bottom zone than males (p = 0.001), whereas males spent more time in the middle (p = 0.005) and top zones (p = 0.005) (**Fig. 2A**).

**Fig. 2.**
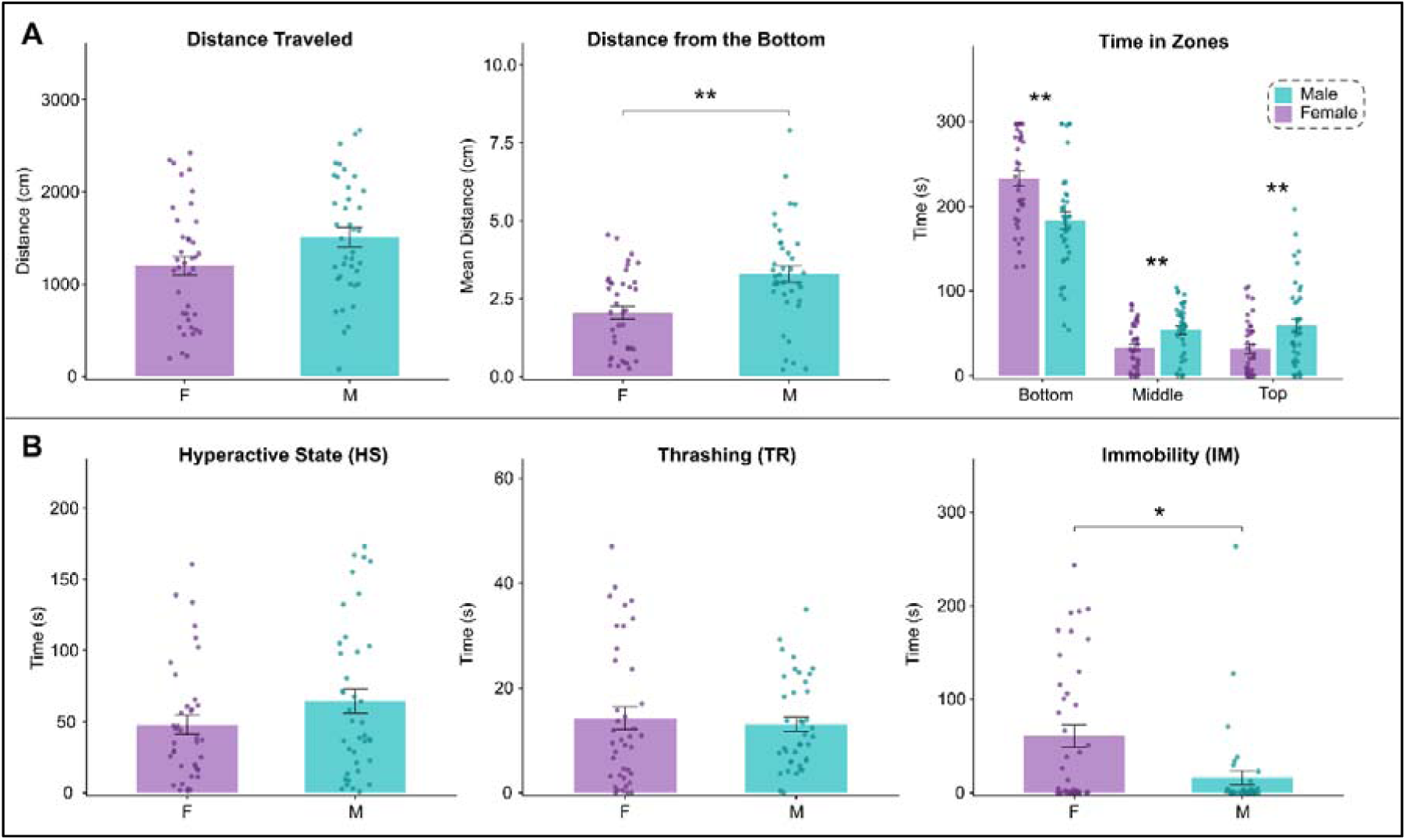
Sex-dependent differences in conventional and ML-derived behavioral parameters. **(A)** Summary of conventional novel tank test (NTT) behavioral endpoints and **(B)** time spent in ML-derived behavioral states, including Hyperactive State (HS), Thrashing (TR), and Immobility (IM), by sex (female and male). Data were analyzed using Welch’s t-tests with FDR correction (Wilcoxon rank-sum tests as sensitivity analysis). Data are presented as mean ± S.E.M. Asterisks indicate significant differences between sexes (*p < 0.05, **p < 0.01, ***p < 0.001; *n* = 39 per sex).

Analysis of machine-learning-derived behavioral states revealed a significant sex difference in occupancy of the IM state, with females exhibiting increased IM occupancy than males (t_(63.8)_ = 3.14, p = 0.011, d = 0.71, 95% CI [0.25, 1.18]). In contrast, occupancy of BE (t_(75.5)_ = −2.04, p = 0.069), HS (t_(71.5)_ = -1.54, p = 0.17), and TR (t_(65.2)_ = 0.45, p = 0.66) did not differ between sexes (**Table S1B**; **Fig. 2B for HS and TR**). Consistent with the machine-learning classification, conventional analysis (**Fig. S3**) also revealed increased immobility duration in females than males (t_(64.27)_ = 3.04, p = 0.012, d = 0.69, 95% CI [0.22, 1.15]). In contrast, absolute turn angle, the behavioral parameter most strongly associated with HS in the correlation analysis, did not differ between sexes (t_(74.55)_ = -1.60, p = 0.16). Adjusting for testing batch did not change whether any sex difference was significant (**Table S1B**): females still showed lower distance from the bottom (batch-adjusted F_(1,71)_ = 12.72, FDR p = 0.007) and greater IM occupancy (F_(1,71)_ = 8.44, FDR p = 0.019), and Sex × Batch interactions were not significant (distance from the bottom, *p* = 0.99; IM, p = 0.18). Within the largest batch alone (20 females and 20 males), females again showed a lower distance from the bottom (d = −0.92, 95% CI [-1.59, −0.24]), whereas the difference in IM occupancy was smaller and its confidence interval included zero (d = 0.28, 95% CI [-0.37, 0.92]; Table S1B).

### Temporal Dynamics Support Stable Sex-Specific Profiles

To characterize the behavioral dynamics of females and males throughout the NTT, conventional and machine-learning-derived measures were analyzed across consecutive 30-s time bins (**Fig. 3**). Significant effects of time were observed for distance traveled (F_(3.00, 228.02)_ = 12.59, p < 0.001, ηG² = 0.05), distance from the bottom (F_(3.04, 231.33)_ = 2.94, p = 0.033, ηG² = 0.02), HS (F_(3.69, 280.76)_ = 14.01, p < 0.001, ηG² = 0.08), TR (F_(5.10, 387.70)_ = 7.83, p < 0.001, ηG² = 0.06), and IM (F_(3.23, 245.46)_ = 3.71, p = 0.010, ηG² = 0.02), indicating progressive behavioral adaptation over the course of the assay. Briefly, within-sex comparisons relative to the first 30-s time bin revealed the following changes within each sex. Males exhibited progressive increases in distance traveled (210–300 s; **Fig. 3A**), HS (210–300 s), TR (210–270 s; **Fig. 3B**), and absolute turn angle (150–300 s; **Fig. S3**), accompanied by reductions in IM at 180, 240 and 300 s (all p < 0.05). Conversely, females exhibited increased distance from the bottom beginning at 180 s and increased TR during the final 90 s of the assay (240–300 s; all p < 0.05). These findings indicate that behavioral adaptation occurred throughout the assay in both sexes.

**Fig. 3.**
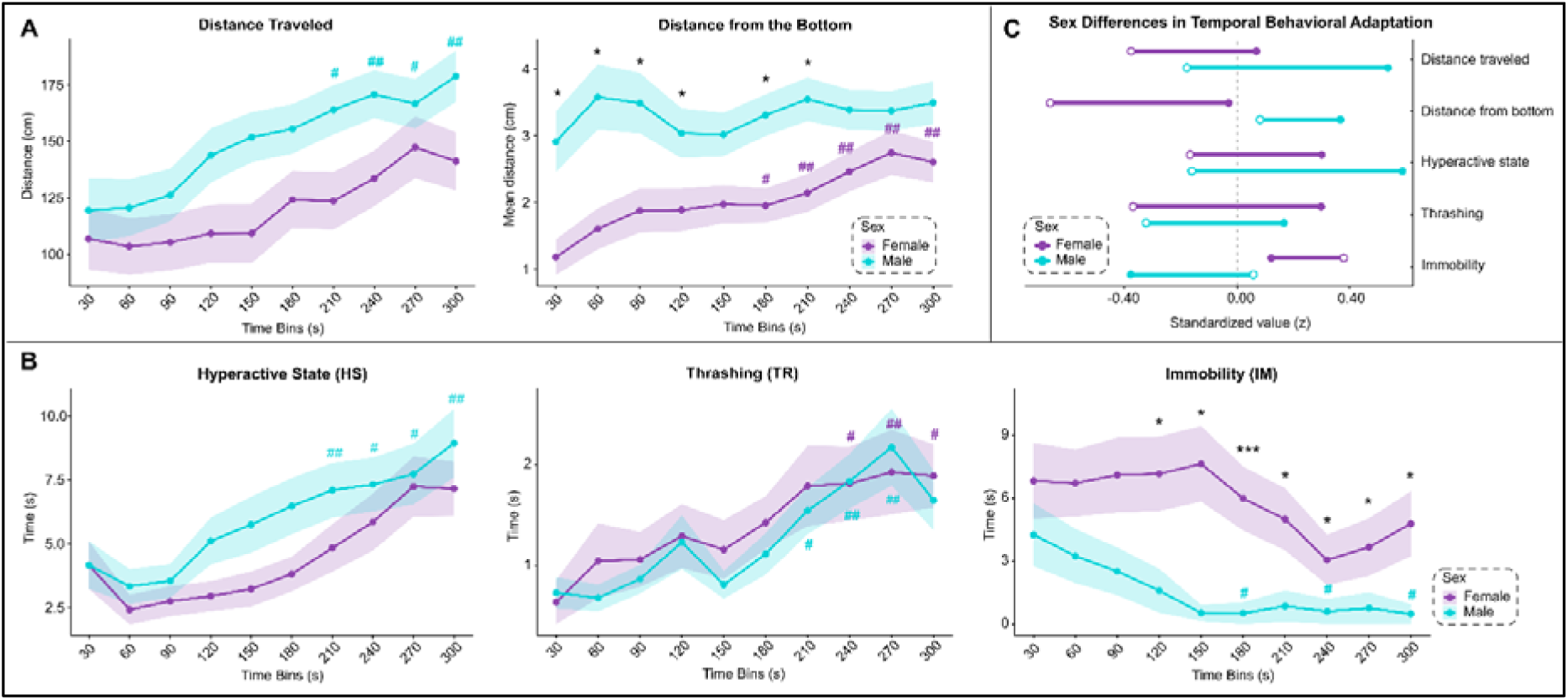
Sex-dependent temporal dynamics of conventional and ML-derived behavioral parameters. Temporal dynamics of **(A)** conventional behavioral endpoints and **(B)** ML-derived behavioral states across the 5-min novel tank test represented in 30-s bins. **(C)** Mean standardized values (z-scores; each measure scaled across all animals and time bins) for females and males in the first (open circles) and final (filled circles) 30-s bin; lines connect the two bins for each sex. Data were analyzed using mixed repeated-measures ANOVA with sex and time as fixed factors, followed by Wilcoxon post hoc tests (Holm-corrected). Data are presented as mean ± S.E.M. Asterisks (*) indicate significant sex effect (female x male), whereas hash symbols (^#^) indicate significant temporal effects within males (blue) or females (purple) when comparing to the first time bin (*p < 0.05, **p < 0.01, ***p < 0.001; ^#^p < 0.05, ^##^p < 0.01, ^###^p < 0.001; *n* = 39 per sex).

Significant main effects of sex were observed for distance traveled (F_(1,76)_ = 4.55, p = 0.036, ηG² = 0.039), distance from the bottom (F_(1,76)_ = 13.85, p < 0.001, ηG² = 0.079), and IM (F_(1, 76)_ = 9.83, p = 0.002, ηG² = 0.066). A main effect of sex was also significant for calculat d immobility (F_(1,76)_ = 9.16, p = 0.003; **Fig. S3**). Post hoc comparisons revealed that sex differences were not uniformly distributed throughout the assay. Males maintained higher mean distance from the bottom during most of the first 210 s of testing (all 30-s bins from 30 to 210 s except 150 s; p < 0.05), whereas females exhibited higher IM from 120 s to the end of the test (120–300 s; all p < 0.05), with the largest difference observed at 180 s (p < 0.001) (**Fig. 3B**). Although significant main effects of sex were detected for distance traveled, no individual time bin remained significant following multiple-comparison correction. No significant Sex × Time interactions were detected for any conventional or machine-learning-derived behavioral measure (all p > 0.27), indicating that, although males and females differed in overall behavioral levels, no significant differences in their temporal trajectories were detected. This does not establish that the trajectories were identical, but rather that the analysis provided no evidence of sex-dependent differences in the time course of adaptation to the novel environment.

To provide an integrated view of behavioral adaptation, each measure was z-scored across all animals and time bins, and the mean of each sex was plotted for the first (open symbols) and final (filled symbols) 30-s time bins (**Fig. 3C**). Both sexes showed a shift toward increased exploration and active behavioral states over time, characterized by increases in distance traveled, distance from the bottom, HS and TR, together with reductions in the time spent in IM state.

### Unsupervised Clustering Identifies Exploratory Behavioral Profiles

To determine whether individual fish could be grouped into behavioral profiles, Louvain community detection on a k-nearest-neighbor similarity graph (k = 9, within the range supported by internal validation metrics including Calinski-Harabasz, silhouette, Davies-Bouldin; **Fig. S2**) was applied to the six summary behavioral features. Four behavioral profiles were identified: Cluster 1 (n = 16), Cluster 2 (n = 23), Cluster 3 (n = 22), and Cluster 4 (n = 17). Cluster stability was evaluated using bootstrap resampling (200 iterations, 80% subsampling) and demonstrated high stability across all clusters (mean Jaccard ≥ 0.78; **Table S3A**). UMAP was used to visualize the resulting clusters in two dimensions (**Fig. 4A**). Cluster 4 was recovered almost unchanged at every k tested (median Jaccard ≥ 0.94 with its best-matching cluster), and k = 8 and k = 10–12 yielded four clusters closely matching the k = 9 solution (median ARI = 0.88–0.93), whereas at k = 7 Clusters 1 and 3 were frequently merged (median ARI = 0.58; **Table S3B**). Comparison of cluster-level behavioral measures revealed marked differences across conventional and machine-learning-derived endpoints. Briefly, significant effects of cluster were observed for distance traveled (F_(3,74)_ = 40.51, p < 0.001), mean distance from the bottom (F_(3,74)_ = 9.91, p < 0.001), IM (F_(3,74)_ = 113.33, p < 0.001), BE (F_(3,74)_ = 60.33, p < 0.001), HS (F_(3,74)_ = 52.50, p < 0.001), TR (F_(3,74)_ = 38.95, p < 0.001), which characterize the partition; because these variables were used to construct the clusters, these comparisons are descriptive rather than independent validation (**Fig. 4B**).

**Fig. 4.**
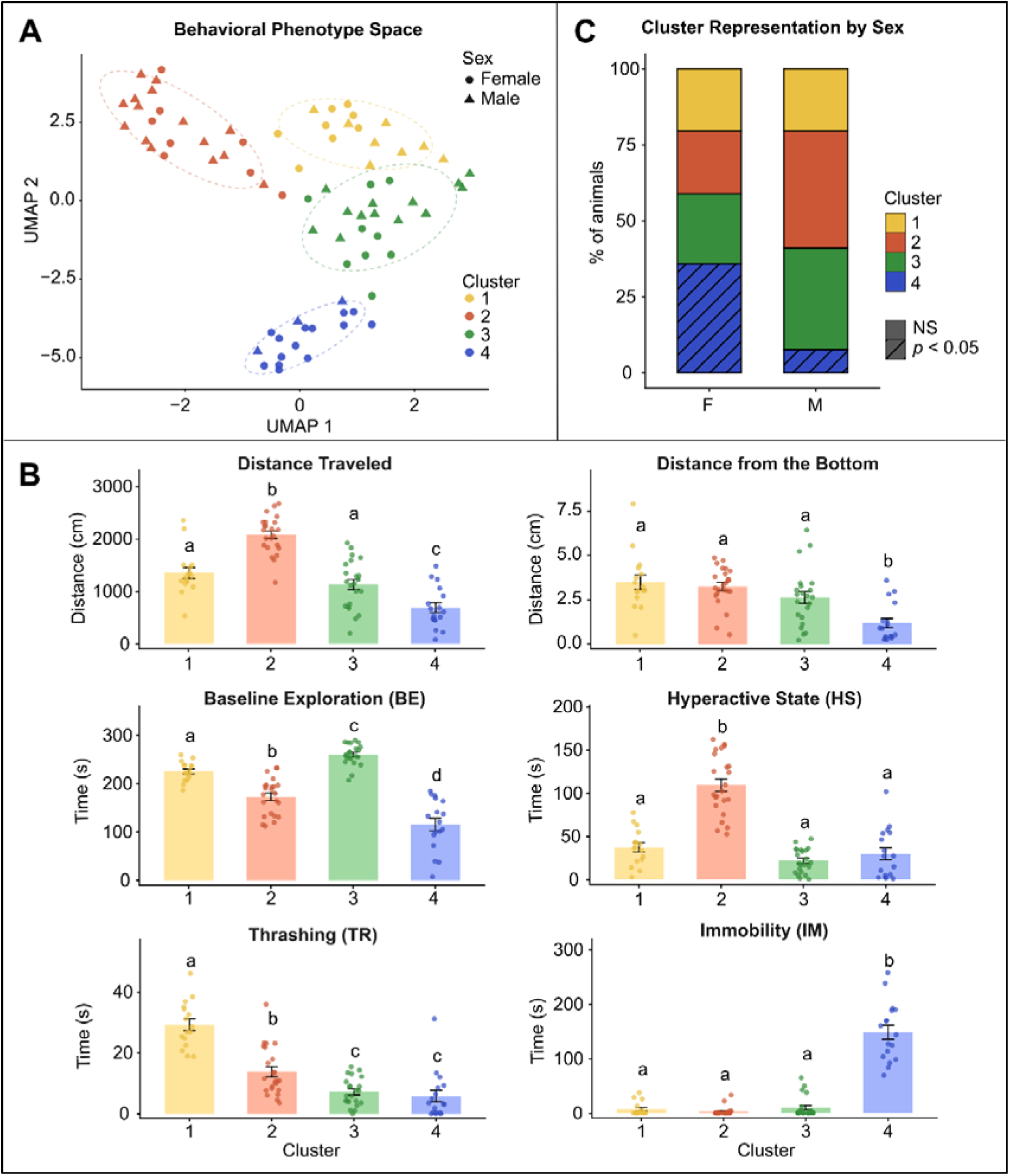
Behavioral profiles identified by exploratory unsupervised clustering. **(A)** Uniform Manifold Approximation and Projection (UMAP) representation of individual behavioral profiles colored according to cluster assignment. Symbols indicate sex (circles = females; triangles = males). **(B)** Conventional and ML-derived behavioral parameters across the four behavioral profiles. Data were analyzed using one-way ANOVA followed by Tukey’s post hoc test. Data are presented as mean ± S.E.M. Different letters indicate significant differences among clusters (p < 0.05). Females/males per cluster: Cluster 1, 8/8; Cluster 2, 8/15; Cluster 3, 9/13; Cluster 4, 14/3. Overall cluster sizes ranged from *n* = 16–23 animals. **(C)** Relative representation of each behavioral phenotype in females and males. Hatched bars indicate a significant deviation from the expected sex distribution determined using permutation testing (BH-adjusted p < 0.05).

Clusters also differed in kinematic measures that were not used for clustering (**Table S3C**), including absolute turn angle (F_(3,74)_ = 40.69), fast-swimming time (F_(3,74)_ = 24.71), tortuosity time (F_(3,74)_ = 19.36), meander (F_(3,74)_ = 12.07) and maximum speed (F_(3,74)_ = 8.02; all FDR-adjusted p < 0.001). Because these measures correlate with state occupancy (**Fig. 1C**), they provide partial rather than fully independent support for the partition. Specifically, Cluster 1 was characterized by elevated TR relative to all clusters (all *p* < 0.01), while maintaining low immobility and similar vertical exploration, suggesting a phenotype characterized by frequent escape-like responses. Cluster 2 displayed the highest locomotor activity and HS occupancy, exhibiting higher distance traveled and HS occupancy than all other clusters (all *p* < 0.001), which may indicate a highly active phenotype characterized by frequent directional changes and erratic swimming trajectories. Meanwhile, Cluster 3 was distinguished by the highest occupancy of BE, exceeding Clusters 1 (p = 0.020) and 2 (*p* < 0.001), while maintaining low occupancy of HS, TR, and IM states, consistent with a stable exploratory phenotype. Notably, distance from the bottom did not differ among Clusters 1, 2, and 3, indicating that the principal distinction among these phenotypes was the pattern of activity-state occupancy rather than vertical tank position. Finally, Cluster 4 was characterized by reduced locomotor activity and vertical exploration, exhibiting lower distance traveled (all *p* < 0.01) and distance from the bottom (all *p* < 0.01), together with elevated immobility relative to all other clusters (all *p* < 0.001). This profile is suggestive of a predominantly passive, bottom-oriented behavioral phenotype.

Further analysis of cluster representation by sex revealed significant enrichment of females in Cluster 4 (BH-corrected *p* = 0.020; **Fig. 4C**). The numbers of females/males were 8/8 in Cluster 1, 8/15 in Cluster 2, 9/13 in Cluster 3 and 14/3 in Cluster 4 (overall association, Fisher’s exact test p = 0.016). Because Cluster 4 was defined largely by high immobility, female enrichment in this cluster may partly reflect the overall sex difference in immobility. Although males were more frequently assigned to Cluster 2 (15 males vs. 8 females), this difference did not remain significant following multiple comparison. Together, these findings indicate that although both sexes occupied all identified behavioral phenotypes, males were numerically more frequent in the high-activity profile (Cluster 2; not significant after correction), whereas females were more frequently associated with the immobile phenotype (Cluster 4).

## Discussion

A challenge in behavioral neuroscience is that aggregate endpoints can obscure how a given behavioral outcome is actually organized. Here, by combining supervised classification of four behavioral states with conventional locomotor and spatial measures, we characterized sex differences and individual-level behavioral organization during exploration of a novel environment. Three principal findings emerged. First, each machine-learning-derived state was associated with a distinct behavioral signature and structured transition profile, indicating that the four-state framework captured biologically meaningful modes of behavior. Second, females showed lower vertical exploration and greater immobility than males, and the immobility difference was detected both by the classifier and by a conventional immobility measure. Both sexes habituated over the test, and direct Sex × Time tests did not indicate different adaptation trajectories. Third, exploratory clustering identified four behavioral profiles, and females were overrepresented in the passive, immobility-dominated profile (Cluster 4).

Machine-learning approaches are increasingly being incorporated into behavioral neuroscience, enabling the automated identification of complex behavioral patterns that are difficult to capture using conventional endpoints (Fontana et al., 2025b; Hageter et al., 2025; Srivastava et al., 2025; Wang et al., 2024). In the present study, the high frame-level classification performance of the XGBoost model indicates that the four expert-defined behavioral states can be identified consistently from pose-derived features. When every frame of continuous recordings from fish not used for training was annotated, agreement between the two raters decreased, mainly around transitions between states, and the model disagreed with each rater to a similar extent as the raters disagreed with each other. Thus, each rater, like the model, makes their own classification errors; however, the model applies the same criteria to every frame and animal, so its errors are consistent rather than observer-dependent, which is an advantage when comparing groups. The states also remained interpretable in terms of established NTT measures, so specific endpoints may serve as practical proxies when classification is not available. For instance, calculated immobility closely tracked IM occupancy, whereas measures such as speed, fast-swimming time, tortuosity time, and absolute turn angle were strongly associated with HS. The state-based framework also captured aspects of behavioral organization not evident from conventional endpoints. The transition structure showed that animals moved repeatedly between discrete behavioral states, with most departures from HS, TR and IM leading into BE; given the high occupancy of BE, this partly reflects state frequency and does not by itself imply a specific organizing role. Such organization cannot be inferred from measures such as distance traveled or zone occupancy alone. Another important finding is that TR, a behavior previously cataloged (Kalueff et al., 2013), showed only limited correspondence with conventional metrics, suggesting that this behavioral mode may be underrepresented in traditional NTT analyses and often overlooked. Interestingly, this behavior has recently been examined in the zebrafish open field test, where it proved sensitive to both anxiogenic and anxiolytic manipulations, supporting its value as a complementary behavioral endpoint (Borba et al., 2025).

Sex differences in behavioral responses to novelty remain comparatively understudied and, when examined, are often evaluated using a limited number of conventional endpoints (dos Santos et al., 2021; Fontana et al., 2020; Genario et al., 2020). Recent large-scale multi-laboratory evidence identified sex as a significant source of behavioral variation in the NTT, despite substantial methodological and environmental heterogeneity across 20 laboratories (Hillman et al., 2025). Our data replicate this pattern, with females showing reduced exploration of the upper tank and increased immobility. Zone-based measures, however, depend on how the water column is partitioned. For example, taller tanks have been shown to improve the sensitivity of the NTT by increasing between-individual behavioral variability (Anwer et al., 2021). Thus, in addition to conventional zone-based measures, we observed that females show lower distance from bottom than males using the continuous metric “distance from the bottom”, which is less dependent on arbitrary tank partitioning and important for future data replicability. Beyond conventional metrics, the present study further demonstrated that sex differences were not accompanied by significant differences in whole-session locomotor activity after correction for multiple comparisons, and that occupancy of most ML-derived behavioral states (BE, HS, and TR) remained comparable between sexes. This distinction is important because it suggests that males and females do not simply differ in overall activity levels or anxiety-like behavior, but rather in specific components of the behavioral response to novelty (*e.g.,* vertical exploration and immobility). Importantly, while endpoint measures identify where such differences occur, they provide limited insight into how these behavioral outcomes emerge throughout the assay. Thus, an important remaining question is: are observed sex differences reflecting distinct processes of adaptation to novelty or simply different endpoint manifestations of a common behavioral trajectory?

Temporal analyses indicated that both sexes exhibited habituation across the assay. Within-sex comparisons revealed the following changes: males showed reduced immobility alongside increases in HS, distance traveled, and turning, whereas females showed a gradual increase in distance from the bottom. However, as no Sex × Time interaction reached significance, these findings do not provide evidence that the temporal patterns differed between sexes. Rather, the most robust temporal finding was that sex differences in distance from the bottom and immobility persisted across much of the assay. Further studies with sufficient power to detect interaction effects are needed to establish whether the dynamics of behavioral adaptation to novelty differ between sexes.

Importantly, HS was strongly associated with activity-related metrics, including locomotor activity, turning behavior, tortuosity, meander, and fast-swimming time. The increase in HS occupancy across the assay, which reached significance within males, raises the possibility that males are not necessarily less anxiety-prone than females, as is often inferred from conventional NTT endpoints. For example, a study has reported increased passive defensive responses in females, including stronger bottom dwelling, freezing, and behavioral responses to conspecific alarm substance and predator exposure, often interpreting these findings as evidence of heightened anxiety (Amar and Ramachandran, 2023). Our findings are consistent with the observation that females exhibit stronger passive behavioral responses, but additionally suggest that males may express novelty and potentially stress through a more active behavioral strategy that is not readily captured by conventional endpoint measures. Rather than necessarily reflecting lower stress responsiveness, higher HS occupancy may indicate an alternative behavioral expression of the stress response as exposure to the novel environment progresses. While speculative, this interpretation highlights the importance of considering behavioral state dynamics when evaluating sex differences in stress-related phenotypes. Future studies integrating physiological measures throughout the assay will be essential to determine whether these behavioral patterns are accompanied by differences in stress-axis activation or instead represent alternative behavioral expressions of comparable physiological stress.

To further investigate sex differences while accounting for previously reported individual differences in behavior (Tran and Gerlai, 2013), we combined conventional NTT metrics with machine learning-derived behavioral states to characterize patterns of overall behavioral organization. Previous work using unsupervised approaches identified multiple exploratory phenotypes in adult zebrafish, including shy, bold, and active exploratory profiles, with phenotype expression influenced by both sex and genetic background (Rajput et al., 2022). Consistent with these observations, our findings suggest that responses to novelty are organized along multiple behavioral dimensions rather than a single continuum of anxiety-like behavior. The profiles differed mainly in how animals engaged with the tank: exploration combined with frequent escape-like thrashing (Cluster 1), the highest hyperactive-state occupancy and distance traveled (Cluster 2), predominantly baseline exploration (Cluster 3), or predominantly immobility (Cluster 4). Female overrepresentation in Cluster 4 is consistent with, and may partly reflect, the overall sex difference in immobility. Clusters 1–3 did not differ significantly in distance from the bottom, showing that animals with similar vertical exploration can differ markedly in behavioral-state composition. Importantly, distinct exploratory phenotypes are also dependent on zebrafish populations (Quadros et al., 2019; Resmim et al., 2023), highlighting the importance of considering inter-individual variation when interpreting group-level behavioral differences. Relative to conventional endpoints, the profiles add two kinds of information: they separate animals with similar vertical exploration but different state composition (Clusters 1–3), and they show that sex differences in group means coexist with substantial overlap, with both sexes represented in every profile. At the same time, the agreement between cluster differences and conventional endpoints supports their interpretability. Together, these findings reinforce that exploratory behavior in the NTT cannot be fully explained by a single axis of anxiety-like behavior or risk-taking. Rather, individuals may achieve similar levels of environmental exploration through different combinations of behavioral states and behavioral strategies. This principle that comparable behavioral outcomes can arise through distinct underlying organizations is likely to generalize beyond any single species or assay, and is particularly relevant for translational research, where sex differences and substantial inter-individual variability are hallmarks of many neuropsychiatric and neurodevelopmental disorders, including autism spectrum disorder (ASD), attention deficit hyperactivity disorder (ADHD), major depressive disorder (MDD), and schizophrenia (Breach and Lenz, 2023; Guma et al., 2017; Ziemka-Nalecz et al., 2023).

While these findings provide new insights into the organization of exploratory behavior in the NTT, several limitations should be considered. The profiles were identified in a genetically heterogeneous population of commercially sourced zebrafish, which limits conclusions about the contribution of genetic background to profile expression, and larger cohorts and defined strains will be needed to test whether they replicate and generalize across populations and laboratories. Classifier performance was estimated with a frame-level split, in which correlated frames from the same animals can contribute to both training and test sets, and training annotations included only clearly identifiable episodes. Validation on continuous recordings of four fish not used for training, including ambiguous and transitional frames, showed agreement with human raters comparable to that between raters, but this sample was small and did not allow grouped-by-fish cross-validation or precise class-specific estimates, particularly for TR where only 24 frames were present in the consensus label. Finally, the clusters should be regarded as exploratory behavioral profiles rather than discrete biological phenotypes: they differed in kinematic measures not used for clustering, but these measures are correlated with state occupancy. A natural next step is to test whether these profiles differ in non-behavioral measures. Neuroendocrine markers are strong candidates, as stress-coping styles in zebrafish are linked to distinct HPI-axis responsiveness and cortisol dynamics that shape exploratory behavior, including vertical exploration in the NTT (Wong et al., 2019).

## Conclusions

In conclusion, by resolving behavior into discrete states, we revealed aspects of the response to novelty that were not apparent from conventional endpoints alone. Females exhibited reduced vertical exploration and increased immobility, whereas the temporal analyses provided no evidence that males and females followed different habituation trajectories. Animals with similar levels of vertical exploration often differed markedly in their behavioral-state composition, suggesting that comparable behavioral outcomes can arise through different behavioral organizations. Consistent with this view, exploratory clustering identified behavioral profiles that were differentially represented between sexes and could not be fully explained by traditional anxiety-like measures. Together, these findings suggest that responses to novelty are structured along multiple behavioral dimensions rather than a single continuum of anxiety-like behavior, highlighting the importance of behavioral states, temporal dynamics, and inter-individual variation for understanding how behavior is organized. More broadly, they illustrate how machine-learning approaches can reveal biologically meaningful organization concealed by aggregate behavioral measures.

## Data availability

All the datasets and analysis scripts (machine learning model training, conventional metrics, statistical analyses, clustering and transitions) are publicly available at: https://github.com/BarbaraDFontana/ML_NTT_SexDifferences.

## Generative AI use statement

During the preparation of this manuscript, the authors used generative artificial intelligence tools to assist with language editing and text refinement. The authors reviewed and edited all outputs and take full responsibility for the content of the publication.

---

**Fig. S1.**
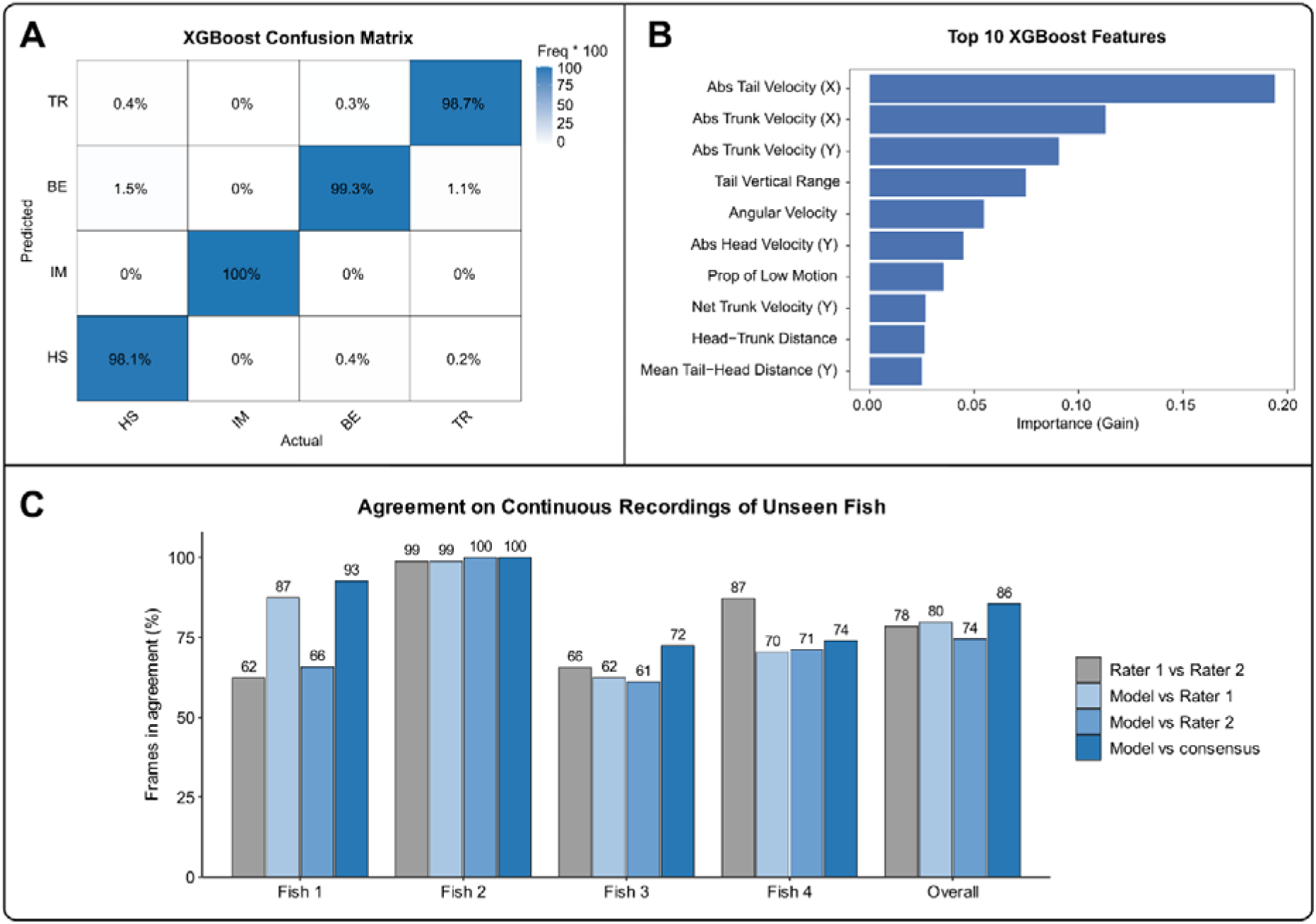
Performance and feature importance of the XGBoost behavioral state classifier and agreement with human raters on fish not used for training. **(A)** Confusion matrix showing classification performance of the XGBoost model across the four behavioral states: Hyperactive State (HS), Immobility (IM), Baseline Exploration (BE), and Thrashing (TR). Each column shows the percentage of test frames of one annotated (actual) class assigned to each predicted class (columns sum to 100%), so diagonal values are class-wise recall. Values were obtained from the frame-level 80:20 test split. **(B)** Top 10 behavioral features ranked according to XGBoost gain importance. Features include kinematic and posture-derived variables extracted from pose-estimation data, including tail velocity, trunk velocity, tail vertical range, angular velocity, head velocity, proportion of low-motion frames, head–trunk distance, and tail–head distance. Additional feature importance metrics and model outputs are available in the project GitHub repository. **(C)** Frame-by-frame agreement on continuous 60-s recordings (1,800 frames each) of four fish not used for model training, in which every frame, including ambiguous and transitional frames, was annotated by two independent raters. Bars show the percentage of frames with the same label for Rater 1 vs Rater 2, the model vs each rater, and the model vs the consensus label (frames in which both raters agreed). Overall pools all 7,202 frames (5,653 consensus frames).

**Fig. S2.**
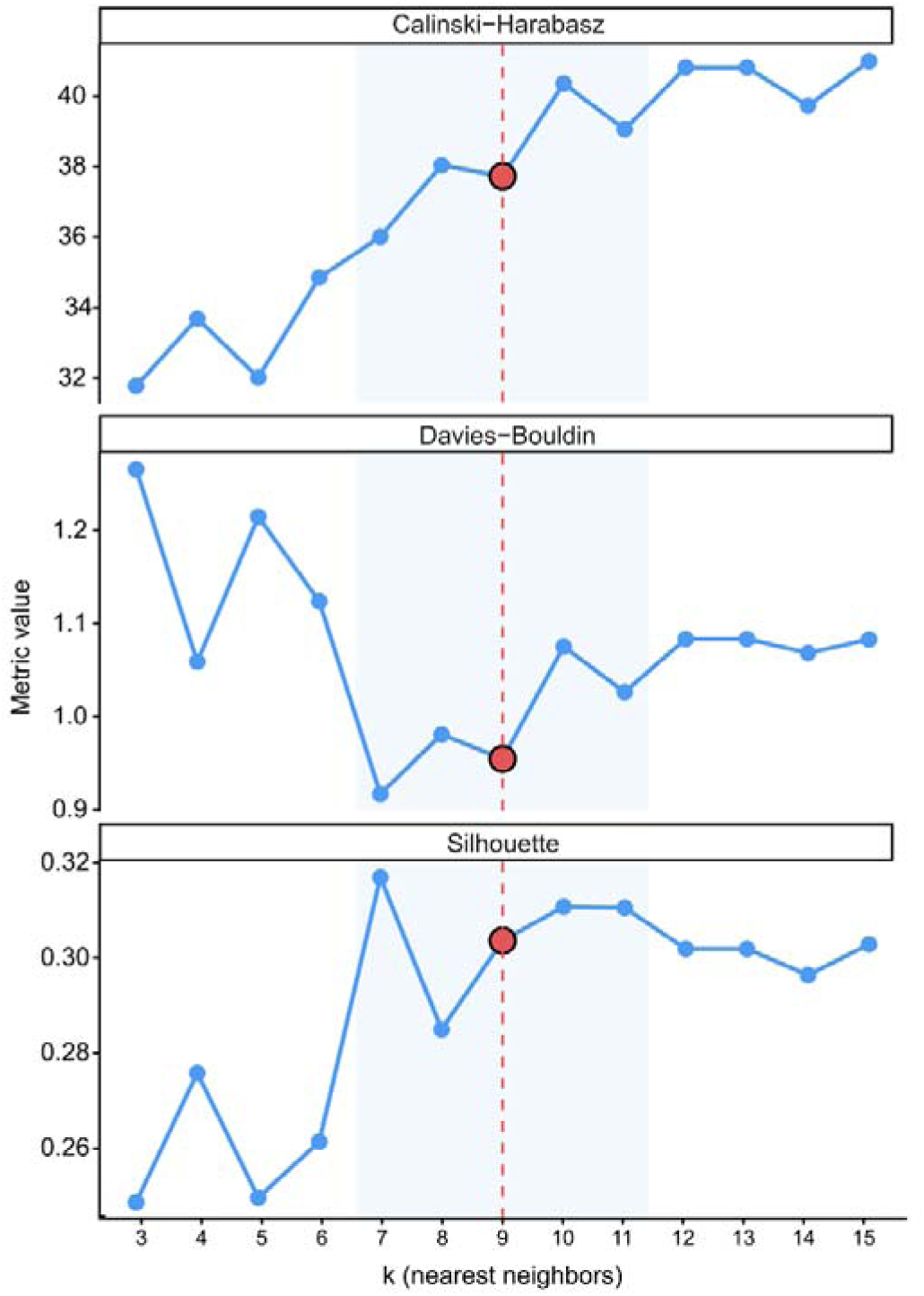
Internal validation metrics used for selection of the k-nearest-neighbor parameter for Louvain clustering. Calinski–Harabasz, Davies–Bouldin, and Silhouette metrics were calculated across a range of k values (3–15) used to construct the k-nearest-neighbor similarity graph. The red dashed line indicates the value used (k = 9), whereas the shaded region denotes the k values with the highest combined rank across the three validation metrics (k = 7–11). Higher Calinski–Harabasz and Silhouette values and lower Davies–Bouldin values indicate improved cluster quality. k = 9 lay within this range and yielded four stable behavioral profiles, and was used for subsequent clustering analyses.

**Fig. S3.**
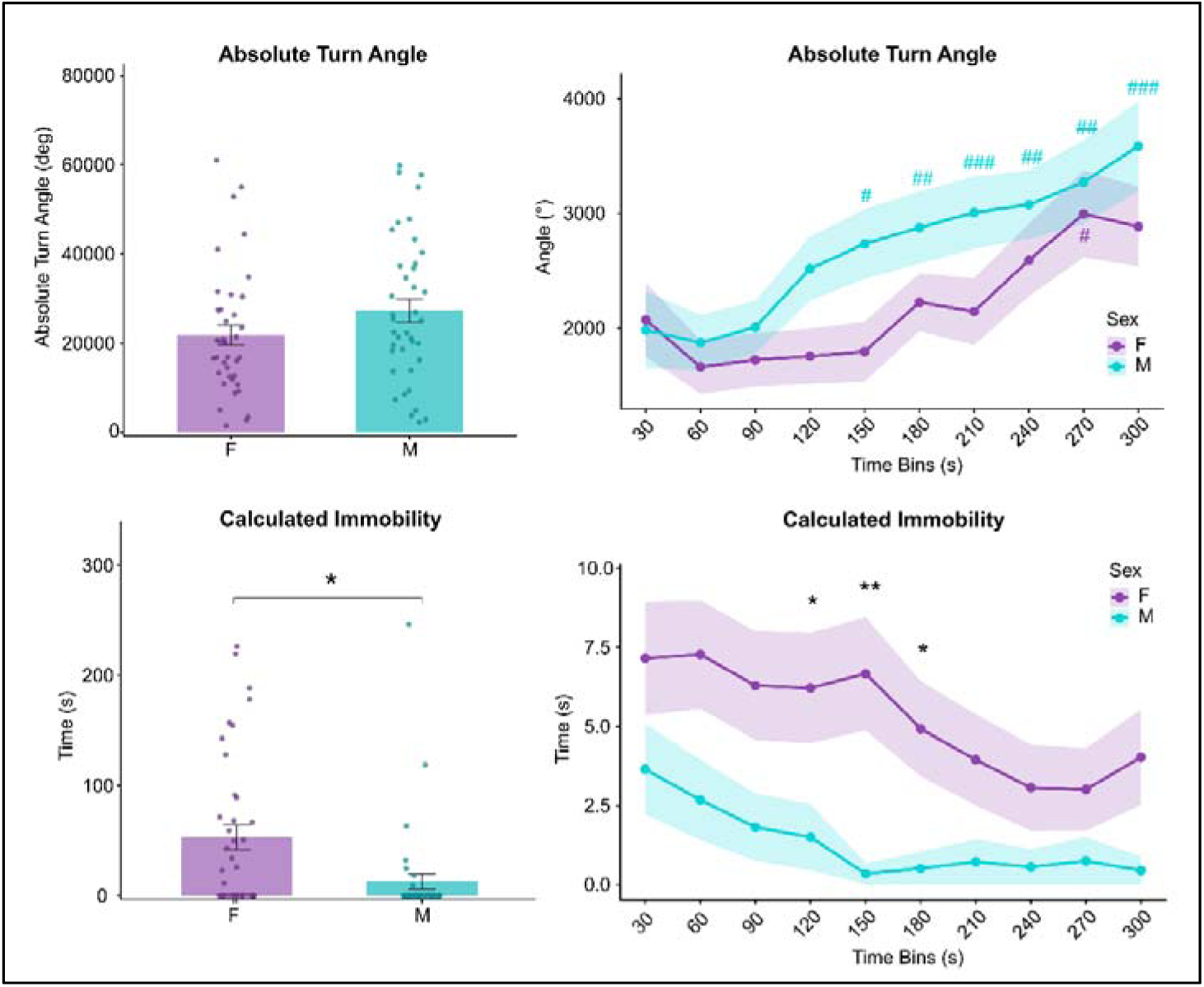
Sex-dependent temporal dynamics of turning behavior and immobility. Conventional behavioral endpoints most strongly associated with the machine learning states HS (absolute turn angle) and IM (calculated immobility). Left panels show total values across the 5-min session for absolute turn angle (deg) and calculated immobility (s). Right panels show temporal dynamics across the test represented in 30-s bins. Data are presented as mean ± S.E.M. Data were analyzed using mixed repeated-measures ANOVA with sex and time as fixed factors, followed by Holm-corrected Wilcoxon post hoc tests where appropriate. Asterisks (*) indicate significant sex differences (female x male), whereas hash symbols (^#^) indicate significant temporal effects within males (blue) or females (purple) when comparing to the first time bin (*p < 0.05, **p < 0.01, ^#^p < 0.05, ^##^p < 0.01, ^###^p < 0.001; *n* = 39 per sex).

