## Supplementary Tables for "Beyond conventional endpoints: sex differences and individual behavioral profiles in zebrafish (*Danio rerio*) responses to novelty"

**Table S1.** Testing batches and robustness of the sex differences to testing batch and to the choice of statistical test.

**(A)** Number of female and male zebrafish contributed by each testing batch.

|  | **Batch 1** | **Batch 2** | **Batch 3** | **Batch 4** | **Batch 5** | **Batch 6** | **Total** |
| --- | --- | --- | --- | --- | --- | --- | --- |
| Females | 20 | 5 | 3 | 3 | 2 | 6 | 39 |
| Males | 20 | 3 | 5 | 3 | 2 | 6 | 39 |
| Total | 40 | 8 | 8 | 6 | 4 | 12 | 78 |

All batches included both sexes; the sex ratio did not differ between batches (Fisher's exact test, p = 0.97).

**(B)** Sex differences (female − male) estimated without (pooled) and with testing batch as a covariate, Sex × Batch interaction, and replication within the largest batch.

| **Endpoint** | **Pooled F − M [95% CI]** | **FDR p** | **Batch-adjusted F − M [95% CI]** | **F (1, 71)** | **FDR p** | **Sex × Batch p** | **Batch 1 only d [95% CI]** |
| --- | --- | --- | --- | --- | --- | --- | --- |
| Distance traveled (cm) | -310.11 [-599.79, -20.43] | 0.062 | -302.41 [-591.55, -13.28] | 4.35 | 0.069 | 0.76 | -0.26 [-0.90, 0.39] |
| Mean speed (cm/s) | -1.03 [-2.00, -0.07] | 0.062 | -1.01 [-1.97, -0.04] | 4.35 | 0.069 | 0.76 |  |
| Distance from bottom (cm) | -1.24 [-1.91, -0.58] | 0.004 | -1.18 [-1.84, -0.52] | 12.72 | 0.007 | 0.99 | -0.92 [-1.59, -0.24] |
| Time in bottom zone (s) | 49.21 [22.46, 75.97] | 0.004 | 46.41 [19.95, 72.86] | 12.24 | 0.007 | 0.98 | 0.88 [0.21, 1.55] |
| Time in middle zone (s) | -20.61 [-33.72, -7.51] | 0.010 | -19.17 [-32.06, -6.28] | 8.80 | 0.019 | 0.56 | -0.65 [-1.31, 0.01] |
| Time in top zone (s) | -27.58 [-46.68, -8.48] | 0.015 | -26.21 [-44.90, -7.51] | 7.81 | 0.019 | 0.94 | -0.81 [-1.48, -0.15] |
| Bottom zone entries (n) | -10.64 [-18.52, -2.76] | 0.021 | -10.10 [-18.21, -1.99] | 6.17 | 0.037 | 0.92 |  |
| Middle zone entries (n) | -21.10 [-37.15, -5.06] | 0.023 | -19.71 [-36.14, -3.29] | 5.73 | 0.041 | 0.99 |  |
| Calculated immobility (s) | 40.86 [14.09, 67.62] | 0.011 | 37.42 [10.96, 63.87] | 7.95 | 0.019 | 0.11 | 0.30 [-0.34, 0.95] |
| Fast-swimming time (s) | -7.86 [-25.58, 9.87] | 0.453 | -7.92 [-24.88, 9.04] | 0.87 | 0.426 | 0.96 |  |
| Tortuosity time (s) | -3.01 [-10.11, 4.08] | 0.453 | -2.95 [-9.56, 3.66] | 0.79 | 0.426 | 0.70 |  |
| Absolute turn angle (deg) | -5,513 [-12,356, 1,330] | 0.160 | -5,385 [-11,997, 1,226] | 2.64 | 0.154 | 0.78 |  |
| Meander (deg/m) | 100 [-153, 354] | 0.460 | 88 [-151, 327] | 0.54 | 0.493 | 0.55 |  |
| Baseline Exploration, BE (s) | -29.18 [-57.65, -0.72] | 0.069 | -26.78 [-55.36, 1.81] | 3.49 | 0.102 | 0.42 |  |
| Hyperactive State, HS (s) | -15.66 [-35.93, 4.60] | 0.167 | -15.13 [-35.65, 5.38] | 2.16 | 0.191 | 0.90 |  |
| Thrashing, TR (s) | 1.14 [-3.92, 6.19] | 0.656 | 1.33 [-3.89, 6.56] | 0.26 | 0.613 | 0.19 |  |
| Immobility, IM (s) | 43.71 [15.95, 71.47] | 0.010 | 40.58 [12.72, 68.43] | 8.44 | 0.019 | 0.18 | 0.28 [-0.37, 0.92] |

Linear models with Type II sums of squares; FDR, Benjamini–Hochberg correction across the 17 whole-session endpoints. Pooled estimates and FDR p values are from linear models including Sex only (equal variances) and may differ in the third decimal from the Welch t-test p values reported in the main text and in (C). Sex × Batch p from a model including the interaction (F(5, 66)). Batch 1 only: Cohen's d (female − male) with 95% CI within the largest batch (20 females, 20 males), shown for key endpoints. BE, Baseline Exploration; HS, Hyperactive State; TR, Thrashing; IM, Immobility.

**(C)** Sensitivity analysis: sex differences tested with Welch's t-test and with the Wilcoxon rank-sum test.

| **Endpoint** | **Welch t-test p** | **Welch FDR p** | **Wilcoxon p** | **Wilcoxon FDR p** |
| --- | --- | --- | --- | --- |
| Distance traveled (cm) | 0.036 | 0.062 | 0.052 | 0.081 |
| Mean speed (cm/s) | 0.036 | 0.062 | 0.052 | 0.081 |
| Distance from bottom (cm) | < 0.001 | 0.004 | 0.001 | 0.007 |
| Time in bottom zone (s) | < 0.001 | 0.004 | 0.001 | 0.007 |
| Time in middle zone (s) | 0.003 | 0.011 | 0.004 | 0.017 |
| Time in top zone (s) | 0.005 | 0.015 | 0.013 | 0.027 |
| Bottom zone entries (n) | 0.009 | 0.021 | 0.013 | 0.027 |
| Middle zone entries (n) | 0.011 | 0.023 | 0.013 | 0.027 |
| Calculated immobility (s) | 0.003 | 0.012 | < 0.001 | 0.007 |
| Fast-swimming time (s) | 0.380 | 0.453 | 0.885 | 0.940 |
| Tortuosity time (s) | 0.400 | 0.453 | 0.332 | 0.404 |
| Absolute turn angle (deg) | 0.113 | 0.160 | 0.099 | 0.141 |
| Meander (deg/m) | 0.433 | 0.461 | 0.984 | 0.984 |
| Baseline Exploration, BE (s) | 0.045 | 0.069 | 0.041 | 0.076 |
| Hyperactive State, HS (s) | 0.128 | 0.168 | 0.194 | 0.254 |
| Thrashing, TR (s) | 0.656 | 0.656 | 0.719 | 0.815 |
| Immobility, IM (s) | 0.003 | 0.011 | 0.005 | 0.017 |

Unadjusted and Benjamini–Hochberg FDR-adjusted p values (17 whole-session endpoints) for the Welch t-test used in the main text and for the Wilcoxon rank-sum test (sensitivity analysis); n = 39 females and 39 males. Both tests led to the same conclusion (FDR p < 0.05 or ≥ 0.05) for every endpoint.

**Table S2.** Class-specific performance metrics (sensitivity, specificity, F1-score, Matthews correlation coefficient, and area under the receiver operating characteristic curve) for the evaluated machine-learning models.

| **Model** | **Class** | **Sensitivity** | **Specificity** | **F1-score** | **MCC** | **AUC** |
| --- | --- | --- | --- | --- | --- | --- |
| RF | HS | 0.946 | 0.995 | 0.959 | 0.924 | 0.998 |
| RF | IM | 0.999 | 1.000 | 1.000 | 0.999 | 1.000 |
| RF | BE | 0.987 | 0.975 | 0.971 | 0.955 | 0.998 |
| RF | TR | 0.951 | 0.994 | 0.965 | 0.944 | 0.999 |
| XGBoost | HS | 0.981 | 0.998 | 0.985 | 0.982 | 1.000 |
| XGBoost | IM | 1.000 | 1.000 | 1.000 | 1.000 | 1.000 |
| XGBoost | BE | 0.993 | 0.992 | 0.989 | 0.984 | 1.000 |
| XGBoost | TR | 0.987 | 0.998 | 0.990 | 0.986 | 1.000 |
| k-NN | HS | 0.909 | 0.993 | 0.934 | 0.922 | 0.951 |
| k-NN | IM | 0.999 | 1.000 | 1.000 | 0.999 | 1.000 |
| k-NN | BE | 0.965 | 0.977 | 0.962 | 0.941 | 0.971 |
| k-NN | TR | 0.969 | 0.981 | 0.954 | 0.940 | 0.975 |
| MLP | HS | 0.847 | 0.971 | 0.850 | 0.828 | 0.971 |
| MLP | IM | 0.997 | 1.000 | 0.999 | 0.999 | 1.000 |
| MLP | BE | 0.909 | 0.943 | 0.904 | 0.851 | 0.964 |
| MLP | TR | 0.869 | 0.963 | 0.873 | 0.832 | 0.964 |

Metrics were computed on the frame-level 80:20 test split; MCC and AUC were computed for each class versus all others. RF, Random Forest; XGBoost, Extreme Gradient Boosting; k-NN, k-Nearest Neighbors; MLP, Multi-Layer Perceptron; BE, Baseline Exploration; HS, Hyperactive State; TR, Thrashing; IM, Immobility; MCC, Matthews correlation coefficient; AUC, area under the receiver operating characteristic curve.

**Table S3.** Stability, sensitivity and characterization of the four behavioral clusters.

**(A)** Bootstrap-derived cluster stability based on Jaccard similarity coefficients (200 subsamples of 80% of animals).

| **Cluster** | **Sample size (n)** | **Mean Jaccard** | **SD Jaccard** | **Stability (> 0.75)** |
| --- | --- | --- | --- | --- |
| 1 | 16 | 0.785 | 0.178 | stable |
| 2 | 23 | 0.870 | 0.111 | stable |
| 3 | 22 | 0.870 | 0.106 | stable |
| 4 | 17 | 0.976 | 0.040 | stable |

**(B)** Sensitivity of the partition to the neighborhood size k (100 random Louvain seeds per k), relative to the selected solution (k = 9).

| **k** | **Runs with 4 clusters (%)** | **ARI vs k = 9, median (5th–95th percentile)** | **Jaccard C1** | **Jaccard C2** | **Jaccard C3** | **Jaccard C4** |
| --- | --- | --- | --- | --- | --- | --- |
| 7 | 33 | 0.58 (0.56–0.93) | 0.35 | 0.80 | 0.58 | 0.94 |
| 8 | 99 | 0.88 (0.71–0.93) | 0.75 | 0.96 | 0.85 | 1.00 |
| 9 | 91 | 1.00 (0.59–1.00) | 1.00 | 1.00 | 1.00 | 1.00 |
| 10 | 100 | 0.93 (0.73–0.94) | 0.88 | 0.96 | 0.92 | 1.00 |
| 11 | 86 | 0.90 (0.68–0.93) | 0.81 | 0.92 | 0.96 | 1.00 |
| 12 | 99 | 0.88 (0.75–0.93) | 0.88 | 0.92 | 0.92 | 0.94 |
| 13 | 100 | 0.83 (0.80–0.93) | 0.88 | 0.83 | 0.92 | 0.94 |

**(C)** Kinematic measures not used as clustering inputs, by cluster (mean ± SEM).

| **Measure** | **Cluster 1** | **Cluster 2** | **Cluster 3** | **Cluster 4** | **F (3, 74)** | **FDR p** |
| --- | --- | --- | --- | --- | --- | --- |
| Maximum speed (cm/s) | 12.0 ± 0.6 a | 17.4 ± 1.1 b | 13.3 ± 1.0 a | 19.0 ± 1.6 b | 8.02 | < 0.001 |
| Fast-swimming time (s) | 20.4 ± 6.6 a | 79.3 ± 8.1 b | 15.5 ± 4.4 a | 22.2 ± 4.9 a | 24.71 | < 0.001 |
| Tortuosity time (s) | 10.0 ± 1.4 a | 31.4 ± 3.8 b | 6.4 ± 0.9 a | 11.5 ± 2.9 a | 19.36 | < 0.001 |
| Absolute turn angle (deg) | 19,402 ± 1,725 a | 43,036 ± 2,363 b | 16,621 ± 1,821 a | 14,866 ± 2,540 a | 40.69 | < 0.001 |
| Meander (deg/m) | 1,473 ± 102 a | 2,061 ± 69 b | 1,406 ± 73 a | 2,083 ± 180 b | 12.07 | < 0.001 |

(A) Hennig (2007): mean Jaccard > 0.75 stable, 0.60–0.75 borderline, < 0.60 unstable. (B) ARI, adjusted Rand index; Jaccard C1–C4, median Jaccard overlap of each k = 9 cluster with its best-matching cluster. (C) One-way ANOVA with Benjamini–Hochberg FDR correction across the five measures; different letters indicate significant differences between clusters (Tukey's test, p < 0.05). These measures correlate with state occupancy and therefore provide partial rather than fully independent support for the partition.
